# HuR negatively regulates RIG-I expression and promotes coronavirus replication

**DOI:** 10.64898/2026.12.04.770850

**Authors:** Matthew Hutchinson, Nuno B. Santos, Anob M. Chakrabarti, Harriet V. Mears, David L.V. Bauer

## Abstract

RNA-binding proteins are central regulators of the innate response to viral infection. Human antigen R (HuR, also called ELAVL1) is an RNA-binding protein which post-transcriptionally regulates gene expression during homeostasis and under cell stress. However, its role in regulating RNA metabolism during viral infection is less well defined. Here, we investigated the contribution of HuR to the innate immune response following viral RNA sensing in human lung epithelial cells, in both human coronavirus infection and stimulation with a synthetic double-stranded RNA agonist. Using improved individual nucleotide-resolution CLIP (iiCLIP), we precisely map HuR binding sites for both HCoV-OC43 and SARS-CoV-2, and show that HuR binds to defined regions of the viral genome, predominantly within the ORF1a and Spike coding regions. We then define how the HuR-RNA interactome shifts in response to RNA sensing, with distinct responses in RNA-stimulated cells compared to *bona fide* viral infection. Among the most bound transcripts was the pre-mRNA encoding RIG-I, a major cytoplasmic double-stranded RNA sensor. Using knockout cell lines, we show that HuR both negatively regulates RIG-I mRNA expression and is required for HCoV-OC43 replication. Together, our data show how HuR-RNA interactome is remodelled during the antiviral response and describe a new function for HuR in negatively regulating cytoplasmic RNA sensing by controlling the induction of RIG-I.

## Introduction

RNA-binding proteins (RBPs) are central regulators of RNA metabolism during homeostasis and in response to cellular stresses (1). During the innate immune response to viral infection, RBPs including the RIG-I-like receptors in the cytoplasm are responsible for sensing viral double-stranded RNA (dsRNA) and initiating antiviral signalling cascades. These pathways must be tightly regulated to avoid excessive cellular damage through dysregulated inflammation.

Human antigen R (HuR), also called ELAV-like protein 1 (ELAVL1), is a ubiquitously expressed RBP and broad-spectrum regulator of mRNA activity and turnover (2–7). It binds strongly to mRNAs containing AU-rich elements (AREs) and the U-rich ‘HuR-binding motif’ (8–10). Under normal conditions HuR is localised to the nucleus and binds extensively to the introns of pre-mRNAs (11–13). Here, HuR regulates pre-mRNA splicing, both by direct association with heterologous nuclear ribonucleoprotein (hnRNP) complexes and through modulation of splicing regulatory factor levels (12–15). A nucleocytoplasmic shuttling sequence mediates continuous movement between the nucleus and the cytoplasm, and cellular stress pathways can promote cytoplasmic HuR accumulation, skewing binding towards mRNA 3’-UTRs (16–19).

AREs are found in the 3’-UTRs of ~7% of cellular mRNAs and are enriched in many interferon-stimulated genes (ISGs) and pro-inflammatory cytokine transcripts (20–22). ARE-containing transcripts are rapidly turned over, through the action of ARE-binding proteins, such as tristetraprolin (TTP) and AUF1. These direct the recruitment of cytoplasmic deadenylases, leading to mRNA degradation by the exosome (23,24). In the cytoplasm, HuR binding stabilises bound transcripts by out-competing TTP and AUF1, as well as blocking miRNA binding sites (18,25–28). Consistently, HuR is described to stabilise cytokine mRNAs and promote inflammatory responses (29–33). Indeed, HuR potentiates innate responses downstream of a range of pathogen-associated molecular patterns (PAMPs), including cytoplasmic DNA and bacterial lipopolysaccharide (32–35).

The role of HuR during viral infection is less well-defined. On one hand, HuR was shown to promote antiviral signalling downstream of RIG-I, a major dsRNA sensor which responds to RNA virus infection, by interacting with a key signalling kinase, TBK1 (36). In this model, HuR restricted the replication of Sendai virus, a model negative-sense RNA virus (36), though the contribution of RNA binding by HuR was not investigated. HuR similarly promoted cytokine mRNA expression in macrophages, following infection with another model negative-sense RNA virus, Hazara virus (37). Remarkably, despite enhanced antiviral signalling, HuR also promoted Hazara virus replication, by binding to and stabilising the viral RNA genome (37). Indeed, HuR is frequently co-opted as a proviral factor during different RNA virus infections, via increased viral RNA stability (38), translation (39,40), or the recruitment of replication co-factors (41,42). While proviral activity is associated with direct binding of HuR to viral RNA, the effect of HuR on the infected cell transcriptome has not been determined.

Here, we investigated how HuR regulates the host response to human coronavirus (HCoV) infection and cytoplasmic RNA sensing. Using improved individual nucleotide-resolution CLIP (iiCLIP), we define the HuR interactome in a human lung epithelial cell line, stimulated with a synthetic RIG-I agonist or infected with HCoV-OC43. We precisely map HuR binding sites for both HCoV-OC43 and SARS-CoV-2, and resolve how host mRNA binding shifts in response to RNA sensing. Finally, we identify RIG-I pre-mRNA as a major HuR target, whose expression is negatively regulated by HuR.

## Results

### HCoV-OC43 is restricted by RIG-I and MDA5 in a human lung cell line

We set out to characterise the role of HuR in the RNA sensing pathway during coronavirus infection in human lung cells. We first established the contribution of RIG-I signalling, and its paralogue MDA5, to HCoV-OC43 infection in A549-Dual ACE2 TMPRSS2 (AAT-Dual) cells. This cell line includes a luciferase reporter to measure interferon regulatory factor (IRF) activation, downstream of PAMP sensing. Wildtype, RIG-I knockout (KO) or MDA-5 KO AAT-Dual cells were infected with HCoV-OC43 at a multiplicity of infection (MOI) of 3 plaque-forming units (PFU) per cell. Viral RNA in the cell supernatant was measured over 72 hours, as a proxy for viral release.

Both RIG-I KO and MDA5 KO cell lines showed a marked increase in HCoV-OC43 replication relative to WT (Figure 1A, S1A) and higher infectious titres at 72 hours post infection (Figure S1B). Luciferase analysis of cell lysates showed IRF induction in wildtype cells, increasing from 16 to 72 hours post infection, which was higher in WT cells compared to KO cells at all time points (Figure S1C). Together, these data support robust activation of innate immune signalling and induction of antiviral responses downstream of cytoplasmic RNA sensing during HCoV-OC43 infection.

**Figure 1.**
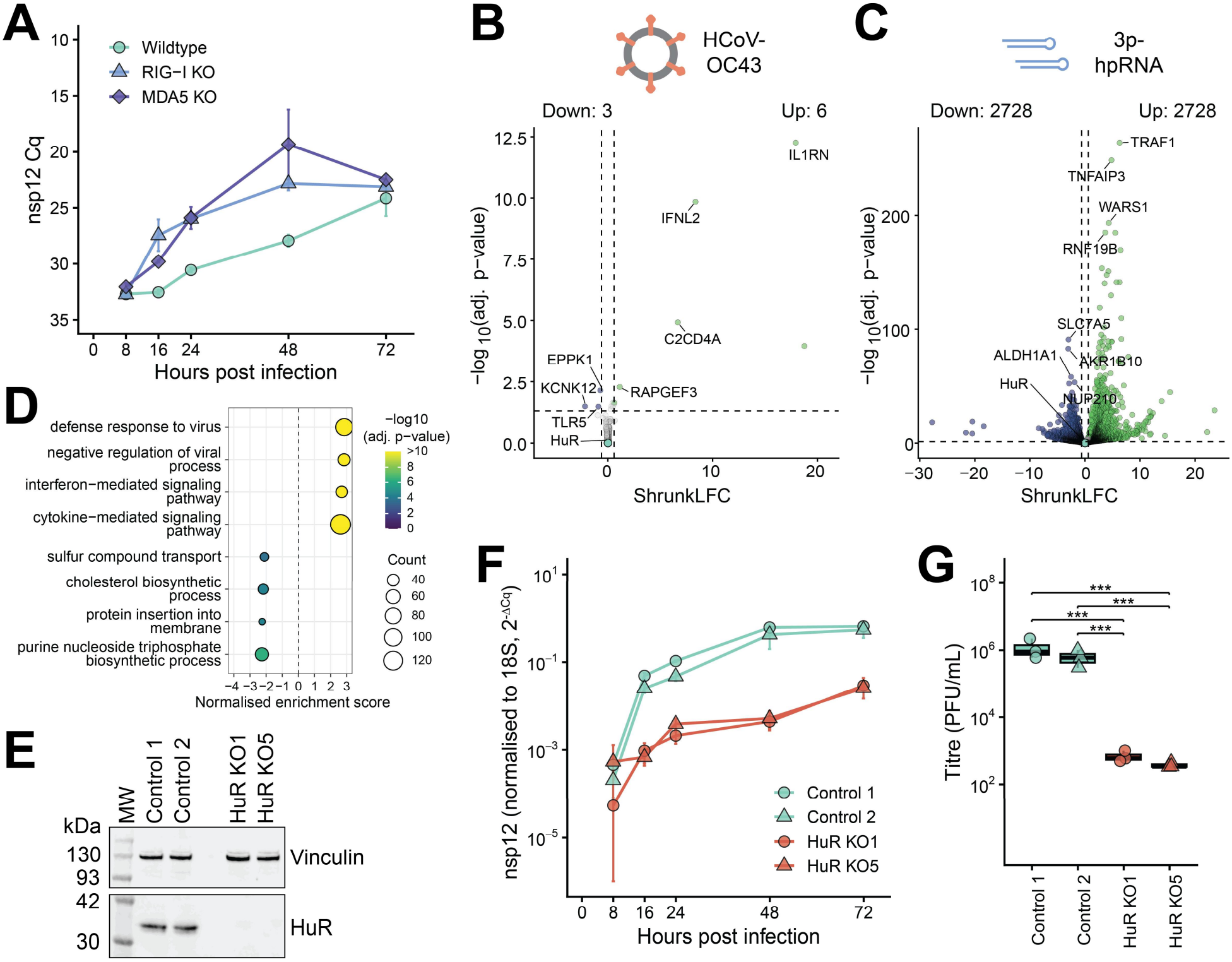
HuR is required for HCoV-OC43 replication in human lung cells. (A) RT-qPCR analysis of viral RNA (nsp12) released in the supernatant from wildtype, RIG-I KO and MDA5 KO A549-Dual ACE2-TMPRSS2 (AAT-Dual) cell lysates, following infection at a multiplicity of infection (MOI) of 3. (B-C) Volcano plots showing differential gene expression in AAT cells 24 hours following infection with HCoV-OC43 (B) or transfection with RIG-I agonist 3p-hpRNA (C), compared to mock cell controls, shown as shrunk log2 fold change (LFC). Data are four biological replicates across two independent experiments per condition. (D) Gene set enrichment analysis of differentially expressed transcripts in 3p-hpRNA-transfected cells, by biological process. (E) Western blot analysis of control and HuR knockout (KO) A549-ACE2-TMPRSS2 (AAT) cells. Control cells were generated using non-targeting guide RNAs. Two independent clones of Control and HuR KO cells were used throughout. Vinculin is shown as a loading control. (F) RT-qPCR analysis of viral RNA (nsp12) from Control and HuR KO cell lysates, following infection at MOI 3, normalised to host 18S rRNA (2^−ΔCq^). Data are means and standard deviations of three biological replicates of two independent cell clones per condition. (G) Infectious virus release from control and HuR KO cells at 72 hours post infection at MOI 3, in plaque-forming units (PFU)/mL. Data are three biological replicates of two independent clones per condition, compared by one-way ANOVA with Tukey’s correction for multiple comparisons. ***, p < 0.001.

We next performed transcriptomic analysis of A549-ACE2-TMPRSS2 (AAT) cells infected with HCoV-OC43 at an MOI of 3 PFU/cell and harvested at 24 hours post-infection; in parallel, AAT cells were transfected with a synthetic hairpin RNA (3p-hpRNA), a potent RIG-I agonist derived from Influenza A virus, to establish the innate response in the presence and absence of viral antagonism. Following HCoV-OC43 infection, we observed limited differential gene expression compared to mock cells (Figure 1B). Gene set enrichment analysis revealed a low-level, but coordinated, upregulation of genes associated with the antiviral response (Figure S1D); notably, IFN-λ2 was strongly upregulated after infection of AAT cells.

By contrast, when we stimulated cells with 3p-hpRNA, we found a strong, coordinated upregulation of inflammatory genes (Figure 1C); this included both type I and type III IFN, consistent with canonical IRF-3 signalling downstream of RIG-I activation in the epithelial compartment. Likewise, we observed coordinated upregulation of cytokine signalling pathway components and transcripts associated with negative regulation of viral processes, indicating activation of antiviral gene expression programmes (Figure 1D). Together, our data demonstrate that AAT cells can sense and respond to non-self RNA; while this response is comparatively muted during HCoV-OC43 infection, it is sufficient to restrict viral replication.

### HuR is a proviral factor in the early stages of HCoV-OC43 replication

We then sought to assess the role of HuR in HCoV-OC43 infection. Two independent clones of HuR KO AAT cells were generated with CRISPR-Cas9, alongside two control cell lines which were treated with a non-targeting guide RNA. Successful HuR knockout was confirmed by western blotting (Figure 1E) and sequencing. Control and HuR-KO cell lines were infected with HCoV-OC43 at a MOI of 3 PFU/cell.

Viral RNA replication was monitored over the course of a single cycle of infection, up to 72 hours, to investigate if HuR impacts the early stages of viral RNA replication. In control cell lysates, both genomic (nsp12, Figure 1F) and subgenomic (M, Figure S1E) RNA levels increased rapidly from 8 to 24 hours post infection in control cells and plateaued at 48-72 hours post infection. In HuR KO cells replication was suppressed, with consistently lower viral RNA than control cells from 16 to 72 hours post infection (Figure 1F, S1E). Likewise, viral RNA in the cell supernatant increased over time in control cells, but remained consistently low in the supernatants of HuR KO cells, indicating minimal productive virus release (Figure S1F-G). When supernatants were analysed by plaque assay at 72 hours post infection, we observed >1000-fold lower infectious virus release in HuR KO cells, compared to controls (Figure 1G). Together these results demonstrate a critical proviral role for HuR in efficient HCoV-OC43 replication, and subsequent infectious virus release, as early as 16 hours post infection.

### HuR binds in the coding regions of betacoronavirus genomic RNA

We then investigated how the RNA interactome of HuR changes during RNA sensing and RNA virus infection. We performed improved individual-nucleotide crosslinking and immunoprecipitation (iiCLIP) analysed by RNA sequencing (Figure 2A), to precisely map HuR binding sites transcriptome-wide during infection (43). Cells were irradiated with UV-C, to covalently crosslink proteins with their bound RNAs, before specific immunoprecipitation of HuR. Reverse transcription is stopped by the polypeptide at the crosslink site and sequencing thus reveals the position of HuR-RNA crosslinks, at nucleotide-resolution. AAT cells were infected with HCoV-OC43 and harvested at 24 hpi. To determine whether HuR binding sites were conserved between betacoronaviruses, we infected VeroE6 cells with SARS-CoV-2 a MOI of 3 PFU/cell and harvested at 24 hours post infection for iiCLIP (Figure S2A).

**Figure 2.**
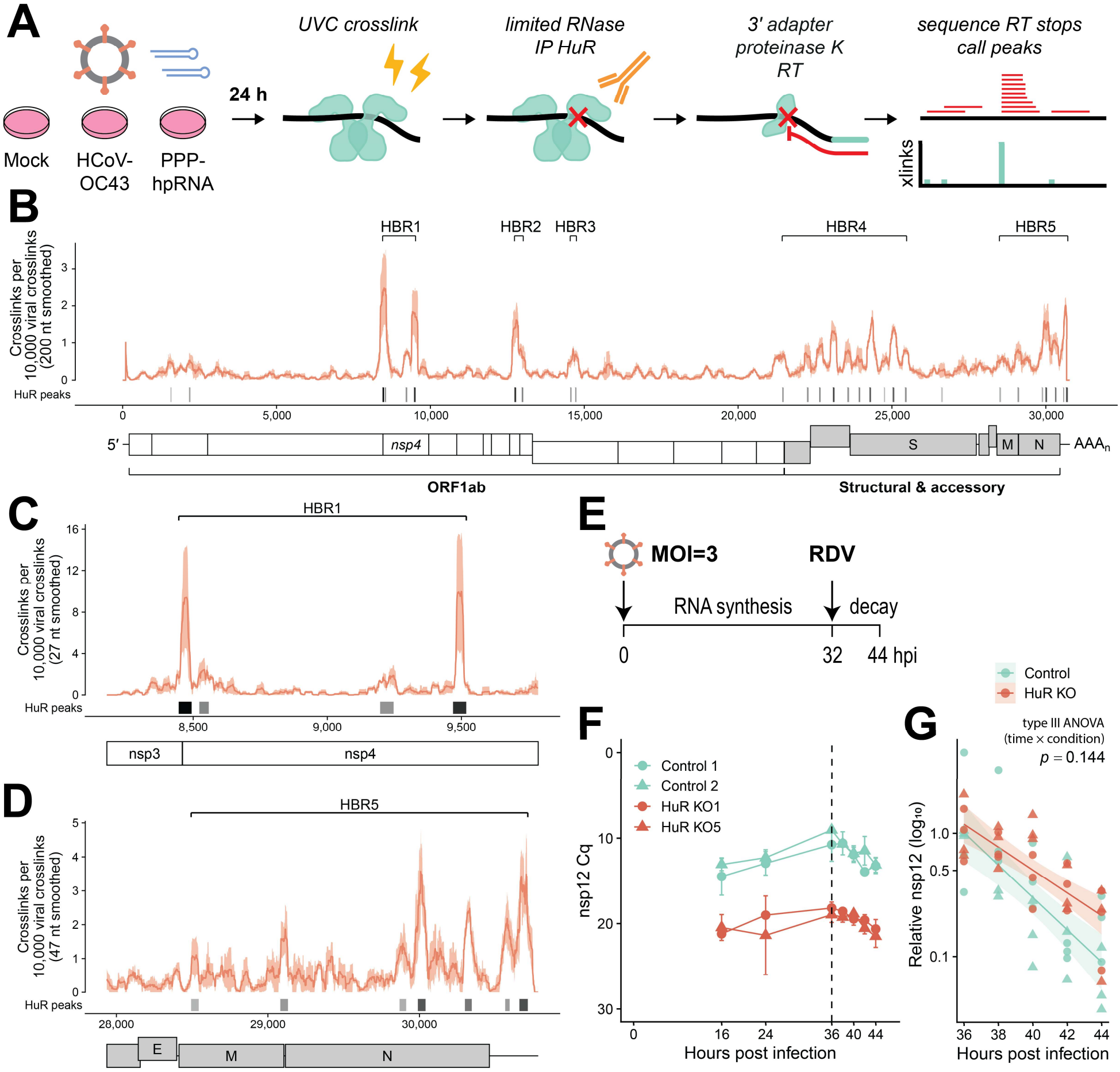
HuR binds within the coding regions of the HCoV-OC43 genomic RNA. (A) Experimental design for individual-nucleotide resolution crosslinking and immunoprecipitation analysed by RNA sequencing (iiCLIP). AAT cells were infected at MOI = 3, or transfected with 3p-hpRNA, to stimulate RIG-I signalling. After 24 hours, cells were UV-crosslinked, prior to immunoprecipitation with anti-HuR. Precipitated HuR-RNA complexes were prepared for sequencing as described in Methods. The 5’ end of each sequencing read represents a HuR crosslink site. (B) Profile of HuR crosslinking to the HCoV-OC43 genome. Crosslink signal was normalised to total viral crosslinks. Data are the mean and 95% confidence interval of four biological replicates across two independent experiments. Significant crosslink peaks were called using Clippy. (C-D) Zoom of major HuR binding regions (HBR) in the nsp4 coding region (C) and the 3′ end (D). (E) Experimental design for viral RNA stability assays. At 36 hours post infection, viral RNA synthesis was inhibited with Remdesivir (RDV), and RNA decay tracked for up to 8 hours. (F) RT-qPCR analysis of viral RNA synthesis and decay. Time of remdesivir treatment is indicated by a dashed line. Data are means and standard deviations of three biological replicates. (G) HCoV-OC43 RNA decay rates in control (green) or HuR KO (orange) cells. RT-qPCR data from (F) were normalised to 36 hours post infection (2^−ΔCq^). Decay curves were fit and compared using a linear mixed model (time × condition interaction was tested by type III ANOVA, p value is shown).

HuR bound non-uniformly to the genomic RNA of both viruses, primarily within coding regions of the genome (Figure 2B, S2B). In HCoV-OC43, we identified five major HuR-binding regions (HBR), containing clusters of significant HuR peaks (see Methods). HBR1 contained two binding peaks within ORF1a, at the 5’ end of the coding region for nonstructural protein 4 (nsp4) (Figure 1C). The second peak in this region overlapped with a significant peak in the SARS-CoV-2 genome (Figure S2C,D), suggesting this HuR binding site is conserved. Both viruses showed substantial HuR binding within the Spike coding region. In HCoV-OC43, HuR peaks were clustered throughout the 5’ end of the Spike gene and the upstream ORFs (Figure S2E), while binding to SARS-CoV-2 Spike RNA was dominated by a large peak at the 5’ end of the ORF (Figure S2F), consistent with a previous *in silico* binding screen (44).

Finally, HuR bound the 3’ end of the HCoV-OC43 genome, within the 3’ end of the N gene and in the 3’-UTR (HBR5, Figure 1D). Peak crosslink intensity at the 3’ end was lower than that in HBR1, indicating lower HuR occupancy at the 3’ end. This was unexpected given the excess of viral 3’ termini in infected cells: during coronavirus replication, 5’ and 3’ co-terminal subgenomic mRNAs are transcribed, which is reflected at the level of RNA-seq with >10-fold more reads mapping to the 3’ end (Figure S3A). In SARS-CoV-2 the 3’-UTR was strongly bound by HuR, with a dominant peak within 3’ terminal hypervariable region (HVR) RNA structure element (Figure S2B,G).

Since HuR 3’-UTR binding is known to stabilise both host and viral mRNAs, we tested whether HuR promoted HCoV-OC43 genome stability. We infected control and HuR KO AAT cells with HCoV-OC43 at an MOI of 3 and allowed infection to progress for 32 hours before treatment with remdesivir (RDV) to halt viral replication and transcription (Figure 2E). Viral RNA synthesis, and subsequent decay, was monitored by RT-qPCR up to 44 hours post infection. After remdesivir treatment, viral RNA decayed steadily in both control and HuR KO cells up to 8 hours post RDV treatment (Figure 2F). While viral RNA was lower overall in HuR KO cells (Figure 2F), consistent with our previous experiments, there was no statistically significant difference in the rate of decay between control and HuR KO cells (Figure 2G).

### The HuR-RNA interactome is remodelled following infection and RNA sensing

When we examined the proportion of viral transcripts bound by HuR during infection, we found that viral reads made up the minority of the HuR interactome. In SARS-CoV-2 iiCLIP samples, less than 0.5% reads mapped to the viral genome (Figure S3B). For HCoV-OC43, despite ~20% of input RNA-seq reads mapping to the viral genome, less than 0.05% of HuR iiCLIP reads were viral, with the majority mapping to the host transcriptome (Figure S3C); this constitutes a relative viral RNA depletion of ~500-fold. We therefore investigated how the dominant HuR-host interactome changes during HCoV-OC43 infection. In parallel, we performed iiCLIP on cells transfected with 3p-hpRNA to directly activate RIG-I signalling. HuR iiCLIP crosslinks were mapped to the host transcriptome, and confident peaks were called using iCount (see Methods).

We first examined changes in HuR binding at the whole gene level, by comparing cumulative crosslink counts across each gene locus (see Methods). Following HCoV-OC43 infection, 64 transcripts showed increased HuR binding (Figure S4A). While overall changes in binding were small, genes involved in the antiviral response and the response to endoplasmic reticulum stress, such as *IFI6*, were enriched (Figure S4B). HuR binding changes were more pronounced following 3p-hpRNA stimulation, with thousands of transcripts showing differential binding compared to mock cells (Figure S4C). These were strongly enriched for genes associated with the antiviral response, including both cytokines and interferon-stimulated genes (Figure S4D). By comparison to HCoV-OC43 infection, where we observed minimal changes to the host transcriptome (see Figure 1B), binding changes were modestly correlated with changes in mRNA abundance in 3p-hpRNA-stimulated cells (R^2^ = 0.45, Figure S4E). This suggests that HuR binding changes following RNA stimulation may be partially driven by transcriptional upregulation, increasing the availability of HuR target mRNAs; it may also reflect HuR-dependent mRNA stabilisation, prolonging transcript abundance, consistent with previous reports (32).

HuR has different roles depending on whether it binds to mRNA 3’-UTRs or pre-mRNA introns. We therefore classified HuR binding by assigning confident iiCLIP peaks according to whether they mapped predominantly to the intron or 3’-UTR of each transcript. Transcripts with over 95% of peak crosslink density in each region were classed as ‘intron-only’ or ‘3’-UTR-only’, respectively. Transcripts with peak crosslinks distributed between both regions were classified as ‘both’. Binding sites in other regions, including the coding region (CDS) and 5’-UTR were classified as ‘other’ and made up less than 7% of all crosslinks across conditions (Figure 3A).

**Figure 3.**
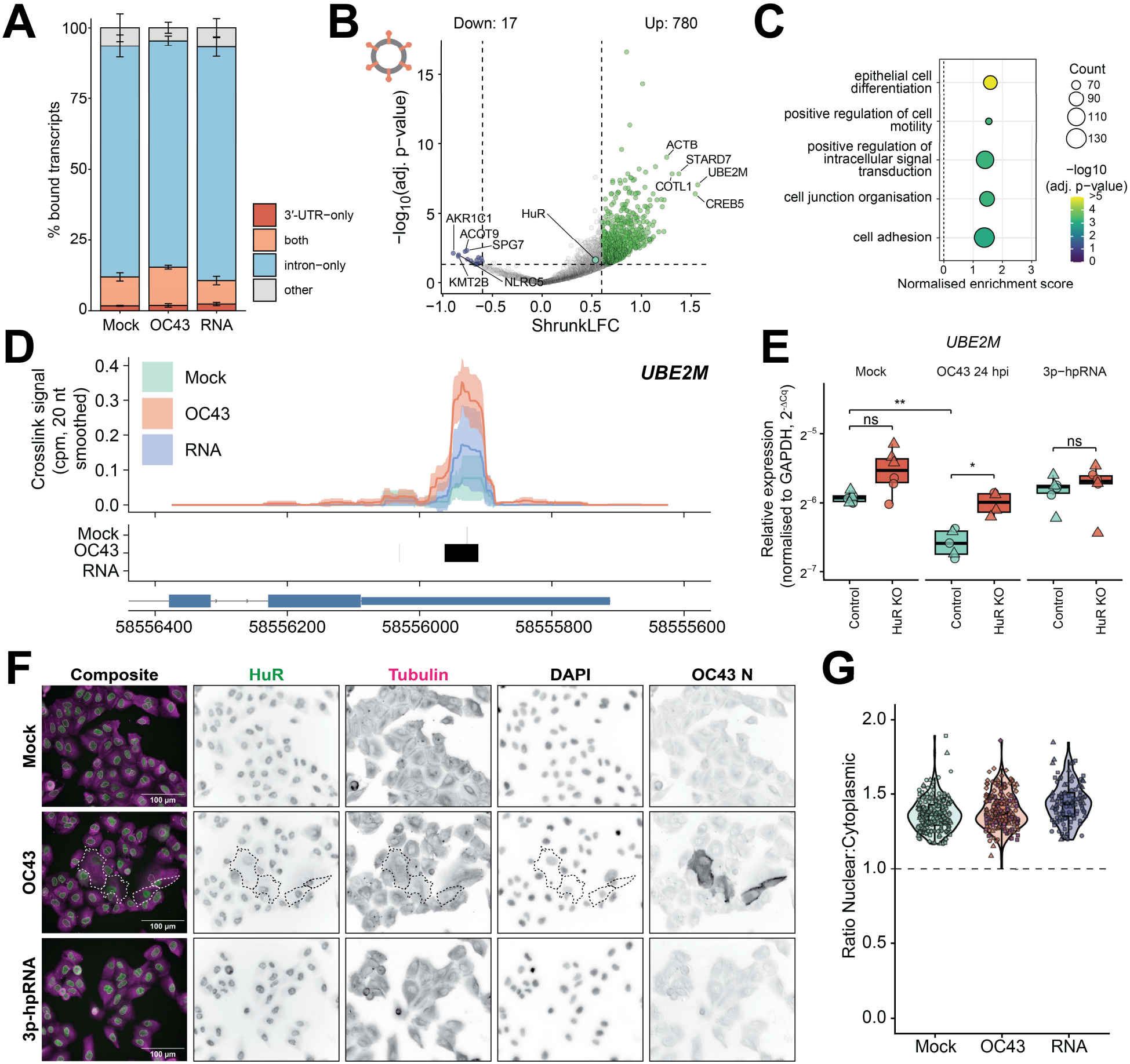
HCoV-OC43 infection skews HuR binding towards 3′-UTRs. (A) HuR binding site classifications in mock, HCoV-OC43-infected (OC43) or 3p-hpRNA-transfected (RNA) cells: >95% peak crosslink density in the intron only, 3′-UTR only, or distributed across both regions. Data are at least four biological replicates across two independent experiments. (B) Volcano plot showing differential HuR 3’-UTR binding in HCoV-OC43 infection, shown as shrunk log2 fold change (LFC) in iiCLIP crosslink counts, compared to mock cells. (C) Corresponding gene set enrichment analysis. (D) HuR crosslinking to the 3′-UTR of the *UBE2M* mRNA, normalised to library size (counts per million, cpm). Data are the mean and 95% confidence interval. Significant crosslink peaks were called using iCount. (E) RT-qPCR analysis of *UBE2M* mRNA in Control and HuR KO cells, 24 hours post infection with HCoV-OC43 at MOI 3 or transfection with 3p-hpRNA, normalised to GAPDH (2^−ΔCq^). Data are at least two biological replicates of two independent clones per condition, compared by one-way ANOVA with Tukey’s correction. *, p <0.05; **, p < 0.01; ***, p < 0.001; ns, not significant. (F) Immunofluorescence microscopy showing HuR localisation in AAT cells, 24 hours after infection with HCoV-OC43 at an MOI of 3, or transfection with 3p-hpRNA. Composite images show HuR (green) overlaid with Tubulin (magenta) as a cytoplasmic marker. Nuclei and infected cells (Nucleocapsid, N) are indicated by dashed outlines. (G) Quantification of HuR localisation. Per-cell nuclear:cytoplasmic ratios were calculated from expanded nuclear masks, from three biological replicates.

Consistent with previous reports, we found that HuR binding in mock cells was predominantly intronic (~90%, Figure 3A). Of these transcripts, ~10% were also bound within the 3’-UTR, while binding to the 3’-UTR alone was rare (~2%). Binding to the 3’-UTR was comparable between mock cells and cells stimulated with hairpin RNA (10% vs 8%, p = 0.21). By contrast, 3’-UTR binding was moderately higher during HCoV-OC43 infection (14%, p = 0.002, Figure 3A), indicating a redistribution of HuR binding. Across all conditions, HuR binding sites were enriched for U-rich and AU-rich motifs, consistent with HuR’s canonical binding motif (Figure S5).

We then resolved differential binding in each region, by comparing crosslink counts within annotated 3’-UTRs or introns, normalised to all HuR crosslinks (see Methods, Figure S6A). Consistent with our transcript-level classification, HuR crosslinking to 3’-UTRs increased following HCoV-OC43 infection, compared to mock cells (Figure 3B). Therefore, while HuR binding changed marginally at the whole-transcript level, HuR is redistributed towards 3’-UTRs upon HCoV-OC43 infection. Differentially bound 3’-UTRs were enriched in genes associated with epithelial cell differentiation, motility and cell-cell junction organisation (Figure 3C), including components of the cytoskeleton, *COTL1* and beta actin, a well-characterised HuR target mRNA.

The transcript with the highest increase in HuR 3’-UTR binding was *UBE2M* (Figure 3D), which encodes a NEDD8-conjugating enzyme that promotes innate immune signalling (45). When we measured *UBE2M* mRNA by RT-qPCR, we found that expression decreased slightly during HCoV-OC43 infection; however, its expression was restored in HuR KO cells (Figure 3E). Therefore, while HuR binding to 3’-UTRs is typically associated with mRNA stabilisation, during HCoV-OC43 infection, HuR is a negative regulator of *UBE2M* expression.

Given 3’-UTR binding is associated with cytoplasmic HuR localisation, we next examined whether HuR distribution changes during HCoV-OC43 infection. AAT cells were infected at an MOI of 3 PFU/cell, or transfected with 3p-hpRNA, and incubated for 24 hours before fixation and staining (Figure 3F). When we stained for the viral Nucleocapsid protein, a marker of infected cells, we observed a lower proportion of cells were infected than would be expected for a high multiplicity infection; this is consistent with our transcriptomics data, which showed a lower percentage of viral reads than previous experiments in wildtype A549 cells (46), suggesting that these AAT cells may be refractory to HCoV-OC43 infection. In all conditions, HuR was predominantly localised to the nucleus (Figure 3F,G), with diffuse staining throughout the cytoplasm, which was not detected in HuR KO cells (Figure S6B). Therefore, in AAT cells, HuR is distributed throughout the cytoplasm and concentrated in the nucleus, but neither HCoV-OC43 infection nor RNA sensing induced HuR re-localisation.

When cells were stimulated with 3p-hpRNA, we saw >1300 differentially-bound 3’-UTRs when compared to mock cells (Figure 4A). Transcripts with increased HuR-3’-UTR binding were enriched for cytokine signalling and innate response mRNAs (Figure 4B), including the chemokine transcripts *CCL5, CXCL11* and *CXCL8* (Figure S6C). We saw increased binding to type I and type III interferons, and classical ISG transcripts, including *IFIT2* (Figure 4C) and *RSAD2* (also called Viperin, Figure S6D). These transcripts were differentially bound in both HCoV-OC43 infection and RNA-stimulation; others were unique to RNA-stimulated cells, including the highly upregulated IFN-λ1 transcript and other cytokines (Figure S6E).

**Figure 4.**
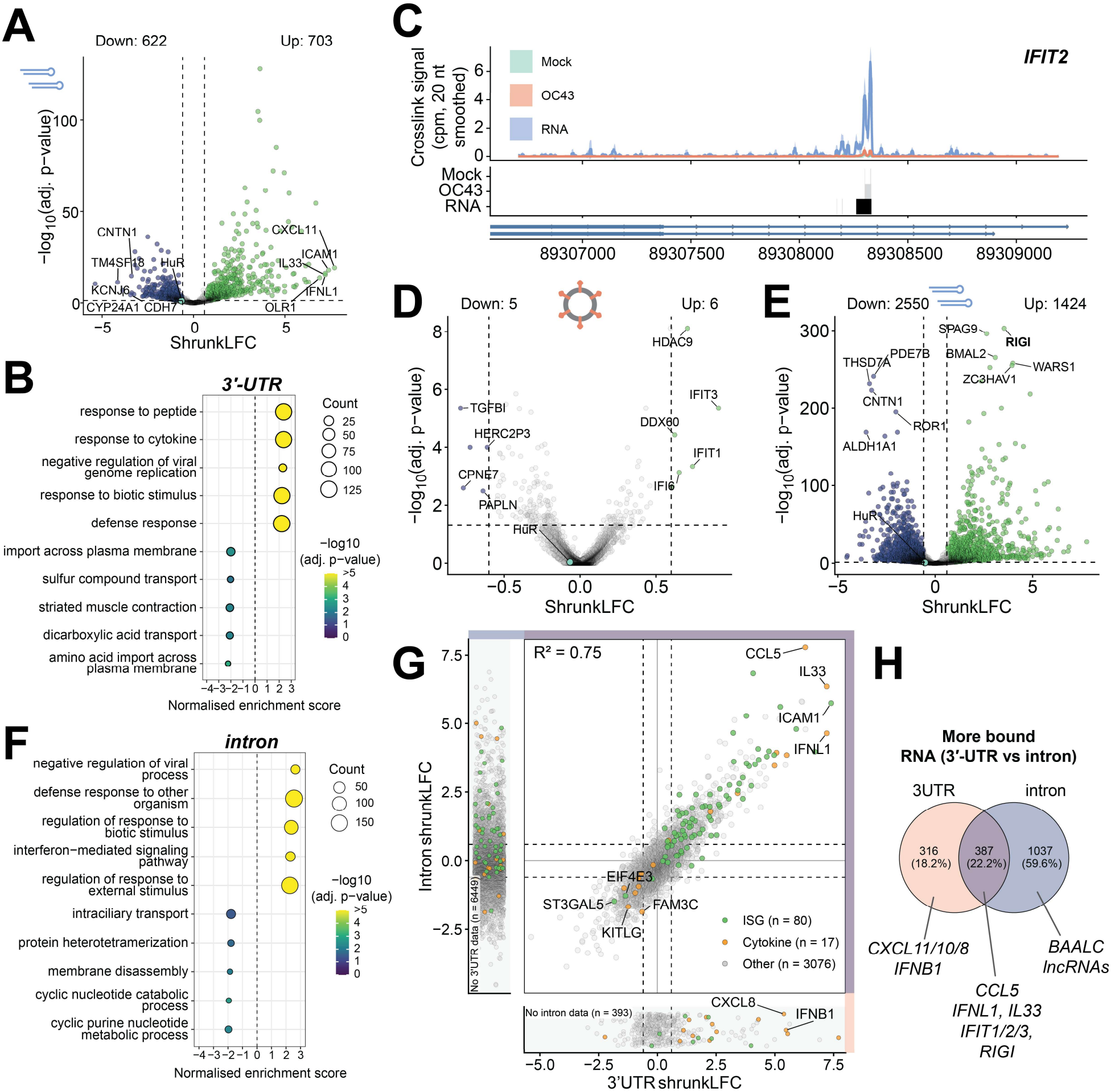
The HuR interactome is remodelled downstream of RNA sensing. (A) Volcano plot showing differential HuR 3′-UTR binding following 3p-hpRNA transfection, compared to mock cells. Data are at least four biological replicates across two independent experiments per condition. (B) Corresponding gene set enrichment analysis. (C) HuR crosslinking to the IFIT2 3′-UTR, normalised to library size (cpm). Data are the mean and 95% confidence interval of at least four biological replicates. Significant crosslink peaks were called using iCount. (D-E) Volcano plots showing differential HuR-intron binding following HCoV-OC43 infection (D) or 3p-hpRNA transfection (E), compared to mock cell controls, shown as shrunk log2 fold change (LFC). (F) Gene set enrichment analysis of differentially bound introns 3p-hpRNA-stimulated cells. (G) Scatterplot showing differential HuR binding following 3p-hpRNA stimulation, show as shrunk log2 fold change (LFC) in intronic crosslink counts as a function of shrunkLFC in 3′-UTR crosslink counts, compared to mock cells. (H) Venn diagram of HuR targets with increased 3′-UTR and/or intron binding (shrunkLFC > 0.6, adjusted p < 0.05), following 3p-hpRNA transfection compared to mock cells.

**Figure 5.**
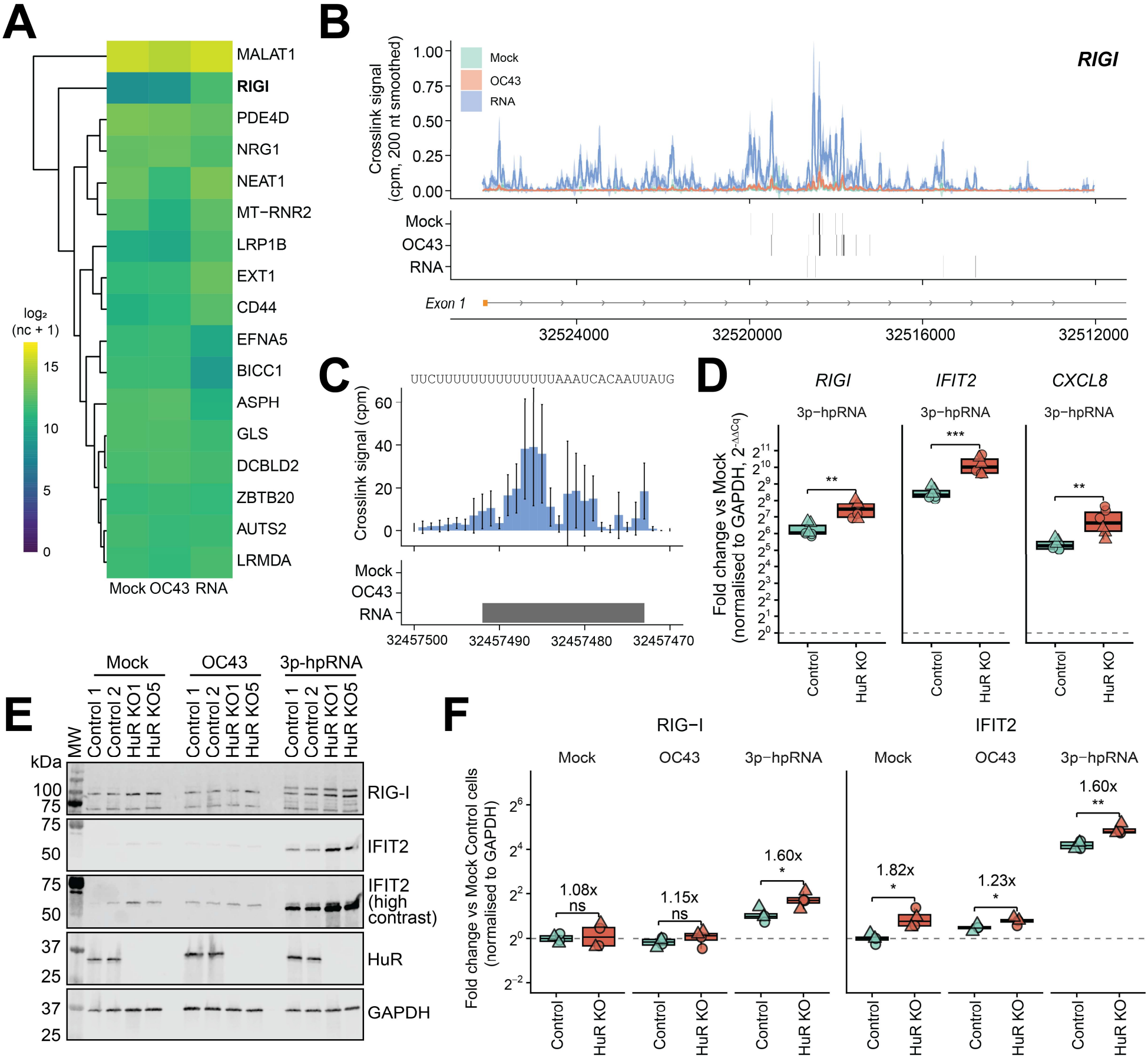
HuR binds to RIG-I pre-mRNA and negatively regulates RIG-I expression. (A) Heatmap showing the top 10 HuR-bound transcripts in mock, HCoV-OC43-infected (OC43) or 3p-hpRNA-transfected (RNA) cells, coloured by log2 normalised counts (nc), averaged across at least four replicates. (B) HuR crosslinking within the first intron of the *RIGI* pre-mRNA. Crosslink signal was normalised to library size and smoothed across a 20 nt window, and shown as the mean and 95% confidence interval of at least four biological replicates. Significant crosslink peaks were called using iCount. (C) HuR crosslinking 52-82 nt upstream of the terminal exon of the *RIGI* pre-mRNA at nucleotide resolution. Data are means and standard deviations of five biological replicates. (D) RT-qPCR analysis of Control and HuR KO cells, showing fold change in *RIGI, IFIT2* or *CXCL8* mRNA expression in 3p-hpRNA-transfected cells (24 hours post transfection, hpt) compared to mock cells, normalised to *GAPDH* (2^−ΔΔCq^). Data are three biological replicates of two independent clones per condition. For each gene, expression in Control and KO cells was compared by pairwise t-tests on log-transformed values. (E) Western blot analysis of Mock, HCoV-OC43-infected (MOI 3, 24 hpi), or 3p-hpRNA-transfected (24 hpt) Control or HuR KO cells. (F) Quantification of (E). Data are two biological replicates of two independent clones per condition. For each condition, expression in Control and KO cells was compared by pairwise t-tests on log-transformed values. *, p <0.05; **, p < 0.01; ***, p < 0.001; ns, not significant.

To interrogate changes in HuR binding, independent of changes in mRNA expression, we employed a two-factor differential binding model (see Methods), using matched input transcriptomes (shown in Figure 1C). This revealed increased per-molecule binding to the 3’-UTRs of transcripts associated with cell adhesion, as well as beta-actin, in cells stimulated with 3p-hpRNA (Figure S6F). This mirrored the HuR binding profile from HCoV-OC43 infection, indicating that cell adhesion and cytoskeletal components may be common target transcripts downstream of RNA sensing. We also observed increased per-molecule binding to the 3’-UTRs of innate immune and stress response transcripts, including *RIGI* and *DDX6*, accompanied by a loss of binding to 3’-UTRs of transcripts associated with RNA processing (Figure S6F).

When we examined intronic binding, we found that HCoV-OC43 infection promoted increased binding to a small subset of ISG pre-mRNAs, including *IFIT1, IFIT3* and *IFI6* (Figure 4D). Following 3p-hpRNA stimulation, intronic binding changes were more pronounced, with thousands of differentially bound transcripts (Figure 4E). These were enriched for transcripts involved in cytokine signalling and antiviral responses (Figure 4F). Unlike in HCoV-OC43 infection, changes to intronic and 3’-UTR binding was strongly correlated following 3p-hpRNA stimulation (R^2^ = 0.75, Figure 4G). Some cytokine transcripts which lack long introns were only bound in the 3’-UTR, including *IFNB1*, while long non-coding RNAs were among the transcripts with the greatest increase to intron-exclusive HuR binding (Figure 4H). Together, in RNA-stimulated cells, we saw a net redistribution of HuR binding towards antiviral and pro-inflammatory transcripts, concomitant with their transcriptional upregulation, and away from homeostatic processes.

### HuR negatively regulates RIG-I expression in AAT cells

Finally, we examined absolute crosslink counts across each gene locus, to determine which HuR binding partners predominated in each condition. Across all conditions, the transcript with the highest HuR crosslink signal was the long non-coding RNA MALAT1, a canonical HuR ligand (13) (Figure 4A, S8A,B). Remarkably, RIG-I was among the top HuR-bound transcripts in 3p-hpRNA-stimulated cells (Figure 4A). RIG-I pre-mRNA was bound in all conditions, particularly within the first intron (Figure 4B). A U-rich binding site ~60-nt upstream of the terminal exon was highly crosslinked in 3p-hpRNA-stimulated cells, but not in mock cells or HCoV-OC43 infection (Figure 4C). Binding to the RIG-I 3’-UTR was also enriched in 3p-hpRNA-stimulated cells, though HuR bound throughout the 3’-UTR, rather than in defined peaks (Figure S7C).

We therefore investigated whether HuR regulates RIG-I expression in AAT cells. Control and HuR KO AAT cells were transfected with 3p-hpRNA, or infected with HCoV-OC43 at an MOI of 3 PFU/cell, for 24 hours. RIG-I mRNA expression was quantified by RT-qPCR, alongside IFIT2, an early ISG which is induced directly downstream of RIG-I signalling and was bound by HuR in both RNA-stimulated and HCoV-OC43-infected cells. GAPDH was included as a control for normalisation, since it was poorly bound by HuR in our iiCLIP experiments, and binding did not change between conditions.

Induction of *RIGI* and *IFIT2* mRNA expression was significantly higher in HuR KO cells, 24 hours after stimulation with 3p-hpRNA, compared to WT cells (Figure 4D). Consistently, both RIG-I and IFIT2 protein expression was significantly higher in HuR KO cells following RNA stimulation (Figure 4E,F). *CXCL8* and *RSAD2* mRNA expression were also higher in HuR KO cells, suggesting a general negative regulation of HuR target mRNAs in AAT cells downstream of RNA sensing (Figure 4D, S7D).

When we examined ISG expression in infection, we found minimal induction of *RIGI* and *IFIT2* mRNA expression, while *CXCL8* was moderately upregulated, consistent with our RNA-seq data (Figure S7E). Infection in HuR KO cells was significantly lower than control cells, consistent with our previous results (Figure S7F). Though induction of *IFIT2* and *CXCL8* mRNA was comparable between WT and HuR KO cells following HCoV-OC43 infection, *RIGI* expression was slightly increased when HuR was knocked out (Figure S7E). At the protein level, RIG-I expression did not change between HCoV-OC43-infected Control and HuR KO cells, while IFIT2 protein expression was slightly higher in KO cells.

Together, our data support HuR as a negative regulator of RIG-I expression, and downstream ISG mRNAs, during RNA sensing in lung epithelial cells.

## Discussion

HuR is a master coordinator of mRNA stability and translation. HuR is described to stabilise transcripts encoding interferons, pro-inflammatory cytokines, and interferon-stimulated genes (ISGs). Despite this, HuR promotes the replication of multiple RNA viruses across diverse viral families (38,39,41,42,47–49). Here, we demonstrated that HuR is a proviral factor during the replication of the human seasonal coronavirus OC43 in a human lung cell line, and found that the HuR host interactome is distinctly remodelled following RNA sensing in the cytoplasm. Remarkably, we found that induction of important innate immune regulators, including the dsRNA sensor RIG-I, is repressed by HuR.

Previous experiments in SARS-CoV-2 infection showed that both pharmacological inhibition and knockout of HuR reduced viral infection (40,50). Consistently, here we report that HuR exerts a pro-viral effect even at early stages of HCoV-OC43 replication in A549 ACE2 TMPRSS2 (AAT) cells. Proteome-wide studies have previously identified HuR as a direct interactor of SARS-CoV-2 and HCoV-OC43 genomic RNA (50–54), though specific HuR binding sites were not resolved. To address this, using nucleotide-resolution crosslinking and immunoprecipitation, we show that HuR principally binds HCoV-OC43 and SARS-CoV-2 genomic RNA within coding regions, particularly in the nsp4 and Spike genes, and at the 3’ terminus. When we measured HCoV-OC43 RNA decay in a remdesivir pulse-chase assay, there was no difference in the rate of viral RNA decay between wildtype and HuR knockout cells, arguing against a role for HuR in stabilising coronavirus genomic RNA. This contrasts previous studies in Sindbis virus, where sequestration of HuR on the viral 3’-UTR promoted viral replication by increasing viral RNA stability (38).

A recent report found that HuR bound to the 5’-UTR of SARS-CoV-2 and promoted recruitment of polypyrimidine tract-binding protein (PTB), enhancing translation initiation on a luciferase reporter RNA bearing the SARS-CoV-2 5’-UTR (40). Here, we did not observe reproducible HuR binding to the 5’-UTR, suggesting that interactions with the 5’-UTR may be indirect, transient, or involve a small subset of the genomic RNA pool. While PTB has been shown to bind to coronavirus genomic RNA (51), it was previously described to decrease coronavirus RNA stability (55), in a similar manner to hepatitis C virus, where PTB is displaced by HuR to promote genome stability (41,42). Therefore, the mechanism of HuR:PTB-mediated translation enhancement remains unclear.

We observed distinct changes in host mRNA binding by HuR downstream of HCoV-OC43 infection compared to direct stimulation of RIG-I. In cells where RIG-I signalling was strongly stimulated with a synthetic hairpin RNA, to initiate a robust and homogeneous innate response, HuR binding to both 3’-UTRs and intronic regions was increased on innate immune and inflammatory transcripts, concomitant with their substantial upregulation. By contrast, we observed minimal upregulation of inflammatory response genes following HCoV-OC43 infection. This may reflect viral antagonism of innate responses, or a dominant bystander cell population, which can mask the transcriptional response of infected cells (46). Indeed, while we infected a high theoretical multiplicity, AAT-Dual cells were relatively refractory to HCoV-OC43 infection, compared to our previous studies in wildtype A549 cells (46). Nevertheless, infection promoted a distinctive shift in HuR binding towards 3’-UTRs, especially in transcripts associated with the actin cytoskeleton. The transcript with the highest increase in HuR binding following infection encodes the neddylation enzyme UBE2M, which was previously shown to protect RIG-I from degradation in macrophages, enhancing innate sensing, as well as regulating cell cycle progression (45,56).

While inflammatory stimulation of monocyte cells has been shown to drastically increase 3’-UTR binding and redistribute HuR to the cytoplasm (32), we found that in lung epithelial cells, HuR bound predominantly to pre-mRNA introns and remained concentrated in the nucleus, with diffuse signal in the cytoplasm. There was a modest increase in 3’-UTR binding during HCoV-OC43 infection, but during hairpin RNA stimulation 3’-UTR binding was redistributed rather than globally increased. This contrasts with hepatitis C virus infection, where changes to HuR phosphorylation promote cytoplasmic accumulation and viral RNA binding in infected hepatocytes (42). Intriguingly, PARP1, which is known to drive HuR cytoplasmic localisation (57), showed decreased HuR binding during RNA stimulation; it is plausible that PARP1 mRNA destabilisation contributes to HuR nuclear retention in RNA-stimulated AAT cells.

Among the most enriched classes of HuR-bound transcripts in RNA-stimulated cells were inflammatory cytokine mRNAs, including type I and type III interferons and several chemokines, consistent with previous reports (58–60). HuR binding was enriched in the 3’-UTR of CXCL8 (also called IL-8) mRNA; CXCL8 is a neutrophil chemoattractant and key effector of end organ damage in immune-mediated inflammatory diseases, including systemic lupus erythematosus (SLE) and severe COVID-19 (61–63). Previous reports have shown CXCL8 mRNA is bound and stabilised by HuR during inflammatory stimulation of monocytes and during rhinovirus infection (31,32). By contrast, we found that HuR did not affect *CXCL8* mRNA induction in HCoV-OC43 infection, while in RNA-stimulated cells, HuR negatively regulated *CXCL8* expression.

While HuR is generally considered to promote mRNA stability, it negatively regulates gene expression in several contexts. Conditional knockout of HuR from myeloid cells results in higher inflammatory cytokine responses and increased susceptibility to colitis in mice, while HuR overexpression promoted translational silencing of cytokine mRNAs (64,65). Likewise, HuR negatively regulates the transcription of the proinflammatory chemokine CCL5, limiting recruitment of macrophages to tumours (66). During homeostasis, nuclear HuR mediates alternative polyadenylation of its own mRNA, promoting the expression of an unstable transcript isoform, to limit HuR accumulation (67).

In this study, we found that HuR knockout increased expression of the dsRNA sensor RIG-I and downstream ISGs, *IFIT2* and *RSAD2*, at 24 hours post stimulation, implicating HuR as a negative regulator of cytoplasmic RNA sensing. Indeed, HuR was previously shown to destabilise the expression of MDA5, another cytoplasmic RNA sensor (68,69). This contrasts with a previously described role for HuR in potentiating RIG-I signalling, by binding to TBK1, a key kinase in the signalling cascade downstream of activated RIG-I (36). Together, HuR may play a dual role in promoting RIG-I signalling at the protein level, while controlling the extent to which RIG-I mRNA is induced. In turn, we speculate that negative regulation of the innate response may contribute to permissiveness to RNA virus infection. Understanding the full role of HuR in innate antiviral immunity in different compartments is pressing, as HuR inhibitors are in development for anti-cancer therapeutics (70–72), in patients who are already vulnerable to infection.

Together, our data show that the host RNA interactome of HuR is substantially remodelled during RNA sensing and is distinct from the HuR interactome during coronavirus infection, uncovering a novel role for HuR in negatively regulating RIG-I mRNA expression during the antiviral response.

## Acknowledgements

We acknowledge the Francis Crick Institute Cell Sciences Science Technology Platform (STP), for supporting cell line maintenance and testing, and the Francis Crick Institute Genomics STP for their contributions to mRNA library preparation and sequencing, and access to equipment. We thank Flora Lee for her protocols and advice when establishing iiCLIP.

## Funding

This work was supported by the Francis Crick Institute which receives its core funding from Cancer Research UK (grant number CC2166), the UK Medical Research Council (grant number CC2166), and the Wellcome Trust (grant number CC2166). This work was also supported by the UK Medical Research Council (grant number MR/W005611/1, MR/Y004205/1 to DLVB); a University of Bristol School of Cellular and Molecular Medicine Lectureship (to HVM); a Wellcome Early Career Award (grant number 225081/Z/22/Z to AMC); and an EMBO Postdoctoral Fellowship (grant number ALTF 257-2022 to NBS). MH was supported by a Francis Crick Institute PhD studentship. The funders had no role in the study design, data collection and analysis, decision to publish, or preparation of the manuscript.

## Competing interests

The authors declare that there are no conflicts of interest.

## Methods

### Cell culture

Cells were maintained in DMEM supplemented with 10% foetal bovine serum (FBS) and 1% penicillin-streptomycin, and passaged at 80% confluence. VeroE6 cells were obtained from the Pasteur. Wildtype, RIG-I KO and MDA5 KO A549-Dual hACE2-TMPRSS2 cells were purchased from InvivoGen; maintenance media was additionally supplemented with Blasticidin 100 μg/mL, Zeocin 100 μg/mL, Hygromycin B Gold 100 μg/mL, Puromycin 0.5 μg/mL and Normocin 100 μg/mL. HuR KO A549-ACE2-TMPRSS2 cells were generated by Genscript using a proprietary CRISPR single-guide RNAs:Cas9 protocol (GenCRISPR™ system); Control cells were generated in parallel using non-targeting guide RNAs. Isogenic cell clones were verified using Sanger sequencing. Maintenance media was additionally supplemented with Puromycin 0.5 μg/mL and Hygromycin 300 μg/mL.

### Viruses and infections

HCoV-OC43 was obtained from ATCC (Betacoronavirus 1 VR-1558) and propagated in Mv.1.Lu cells (46). Infectious titres were determined by plaque assay in Mv.1.Lu cells, as described previously (46,73). An early SARS-CoV-2 (hCoV-19/England/02/2020, lineage B) was obtained from the Respiratory Virus Unit, Public Health England, UK, (GISAID accession EPI_ISL_407073).

For time-course infections, 10^5^ cells were seeded into 12-well plates; after 24 hours, media was replaced with DMEM supplemented with 1% FBS and HCoV-OC43 at a multiplicity of infection (MOI) of 3 plaque-forming units (PFU) per cell. Cells were incubated with inoculum for 1 hour at room temperature with continuous rocking, before inoculum was removed and replaced with 1% FBS DMEM. Infections were incubated at 33 °C for up to 72 hours. Supernatants were harvested by freezing, for plaque assay, or diluted 1:1 in direct lysis buffer (10 mM Tris pH 7.5, 150 mM NaCl, 2.5% IGEPAL CA-630, 1:4000 RNaseOUT) incubated at room temperature for 20 minutes for viral lysis (74). Cells lysates were harvested using Trizol.

For remdesivir pulse-chase assays, AAT cells were infected as described above, and incubated for 36 hours, before addition of remdesivir to a concentration of 100 μM, to inhibit further viral RNA synthesis. Cells were incubated for up to 8 hours and lysates harvested in Trizol.

For HCoV-OC43 iiCLIP experiments, AAT were infected at a MOI of 3 PFU/cell in suspension for 1 hour at room temperature with continuous rocking. Cells were seeded into 10 cm dishes and incubated for 24 hours at 33 °C, before harvesting (see below).

### RNA-PAMP stimulation

AAT cells were transfected with 3p-hpRNA at a concentration of 1 ug/mL using DharmaFECT 1 at a ratio of 2:1, in Opti-MEM. Cells were incubated at 33 °C for 24 hours before harvesting (see below).

### RT-qPCR

Lysed supernatants were incubated with 0.2 volumes of EZDNASE, before reverse transcription with the SuperScript VILO cDNA synthesis kit (Invitrogen) at 25 °C for 10 minutes, 50 °C for 10 minutes and 85 °C for 5 minutes. Primer and probe sequences for HCoV-OC43 M gene (75) and nsp12 (46) have been described. For RNA from cell lysates, data were normalised against the host 18S rRNA (Eukaryotic 18S rRNA Endogenous control VIC™/MGB probe, primer limited, Applied Biosystems) and expressed as 2^−DCq^. For calculating RNA decay rates from remdesivir pulse-chase assays, data from were normalised to 36 hours post infection, log_2_-transformed, and a linear mixed model was fit (log_2_(expression) ~ time × condition + (1 | clone)), with time (hours post-infection) and condition (Control vs HuR KO) as fixed effects and clone as a random intercept to account for the two independent clones per condition. Models were fitted by maximum likelihood (REML = FALSE) using the lme4 package (v1.1-38) in R v4.4.2, with Satterthwaite-approximated degrees of freedom and p-values obtained via lmerTest. The significance of the time × condition interaction (i.e. difference between decay rate) was assessed by Type III ANOVA.

### Western blotting

Cells were lysed in CLIP lysis buffer (see below), boiled for 3 minutes in NuPAGE loading buffer, and separated by NuPAGE bis-tris 4% - 12% gels, before wet electrotransfer onto 0.2 um nitrocellulose membranes. Membranes were probed with anti-HuR (1910-1-AP, ProteinTech), anti-Vinculin (42H89L44, Invitrogen), anti-RIG-I (PA5-110297, Invitrogen), anti-IFIT2 (12604-1-AP, ProteinTech) or anti-GAPDH (AM4300, Invitrogen), and visualised using IRDye secondary antibodies (Li-Cor) on an Odyssey XF imaging system (Li-Cor).

### Immunofluorescence microscopy

Cells were fixed using 4% PFA (diluted in PBS) for 1 hour at room temperature. Coverslips were blocked in fish gelatine solution (0.02% fish gelatine, 0.01% triton x-100, PBS) for 45 minutes. Primary antibodies were incubated at room temperature for 45 minutes (anti-HUR 1:250, anti-N 1:500), followed by AlexaFluor-labelled secondary antibodies (1:1000), and DAPI (1:5000). Slides were imaged using on an Axiovert 5 microscope (Zeiss).

Images were analysed using FIJI. Nuclei were identified from the DAPI channel after rolling-ball background subtraction (radius = 50 px), Gaussian blurring (σ = 2 px), and Li thresholding; touching nuclei were separated by one erosion pass followed by watershed, and objects were retained within 100–10,000 px^2^ and circularity ≥ 0.3. The cytoplasmic compartment for each cell was defined as an annular ring obtained by expanding the nucleus ROI by 25 px and taking the XOR with the nucleus. Nuclear-to-cytoplasmic (N:C) ratio calculated from the mean HuR intensity in each mask.

### iiCLIP

Crosslinking and immunoprecipitation (CLIP) was performed using the improved individual-nucleotide (iiCLIP) protocol (43). Briefly, media was removed from cells in 10 cm dishes and replaced with 6 mL ice-cold PBS with 1% Phenylmethylsulfonyl fluoride (PMSF). Dishes were crosslinked with 150 mJ/cm^2^ UV-C light (254 nm) once on ice. Cells were harvested by scraping, pelleted, and snap frozen on dry ice. Prior to immunoprecipitation, cell pellets were resuspended in CLIP lysis buffer (50 mM Tris-HCl, pH 7.4, 100 mM NaCl, 1% Igepal CA-630, 0.1% SDS, 0.5% sodium deoxycholate, 10% cOmplete EDTA-free protease inhibitor (Roche), 1:1000 RNaseOUT (Invitrogen)). Lysates were sonicated in a Bioruptor Pico sonicator for 10 cycles with alternating 30 secs on/off at low intensity, and normalised to 1 mg/mL total protein. Lysates were clarified using a Proteus Clarification Mini spin column, then divided for input RNA sequencing (see below) and iiCLIP.

For iiCLIP, RNA was partially digested by incubation with 0.2 units of RNaseI per mL of lysate, for 3 minutes at 37 °C, before reactions were halted on ice. Immunoprecipitation was carried out overnight at 4 °C, using either HuR Rabbit polyclonal 11910-1-AP (Proteintech) or Rabbit control IgG polyclonal 30000-0-AP (Proteintech). Precipitated complexes were washed twice with high salt wash (50 mM Tris-HCl, pH 7.4, 1 M NaCl, 1 mM EDTA, 1% Igepal CA-630, 0.1% SDS, 0.5% sodium deoxycholate) and twice in PNK wash buffer (20 mM Tris-HCl, pH 7.4, 10 mM MgCl2, 0.2% Tween-20), before 3’ end dephosphorylation using FastAP alkaline phosphatase, followed by 3’ ligation of an IR800-labelled adaptor using T4 RNA ligase. Excess adaptor was removed using RecJf exonuclease, before separation of RNA-protein complexes on a NuPAGE 4 – 12% Bis-Tris gel. Separated complexes were transferred to nitrocellulose membrane by wet transfer and imaged on a Li-Cor Odyssey XF instrument.

RNA-protein complexes were cut from the nitrocellulose membrane and extracted by incubation with 0.5 ug/uL proteinase K for 60 minutes at 50 C, before addition of 1 volume of Phenol:Chloroform:Isoamyl Alcohol in a phase lock heavy tube for extraction of the aqueous phase. Barcoded reverse transcription primers were added prior to ethanol precipitation. Primers were annealed at 65 C for 5 minutes, before reverse transcription using Superscript IV for (25 °C 5 min, 50 °C 10 min, 55 °C 10 min). cDNA was incubated with 2 units of Exonuclease I for 15 minutes at 37 C, then RNA was hydrolysed by addition of 1M NaOH and incubation at 85 C for 15 minutes. NaOH was neutralised by addition of 1M HCl. cDNA was purified using 3 volumes of Agencourt AMPure XP beads (Beckman Coulter).

cDNA was circularised using CircLigase II ssDNA ligase (Lucigen), purified using 3 volumes of AMPure XP beads, then PCR amplified using Solexa P5/P3 primers using Phusion HF Master mix for 18 PCR cycles (98 °C 20 sec, 65 °C 30 sec, 72 °C 45 sec, 72 °C 3 min). Amplification was verified by TBE gel electrophoresis before libraries were pooled and purified using 1.8 volumes AMPure XP beads. Libraries (1.8 pM) were sequenced with an Illumina NextSeq 500/550 75 cycle high output kit with 5% PhiX spike-in.

### RNA sequencing and data analysis

Cell lysates were prepared as described above. RNA was extracted using Trizol LS using the Direct-zol RNA miniprep kit (Zymo Research). Libraries were prepared using the Watchmaker RNA with Polaris depletion kit according to the manufacturer’s instructions and sequenced on the NovaSeq 6000 by the Francis Crick Institute Genomics Science Technology Platform.

Data were processed using the nf-core rnaseq pipeline (v3.14.0 https://doi.org/10.5281/zenodo.10471647). Sequences were aligned to a hybrid reference file containing the human genome (GRCh38) and the HCoV-OC43 reference genome (Betacoronavirus 1 VR-1558), using the GENCODE v43 annotation. Gene counts and lengths from star-salmon were used as inputs for DESeq2 and mapped BAMs were used for rMATS analysis.

### iiCLIP data analysis

Data were processed using the nf-core/clipseq pipeline (v1.0.0 https://doi.org/10.5281/zenodo.4723017). Reads were pre-mapped to human small RNAs, to filter out rRNA, tRNA and other small RNA sequences, then mapped to a hybrid reference file containing the human and HCoV-OC43 genomes, as above, or a hybrid reference containing the repeat-masked Chlorocebus sabaeus genome (ChlSab1.1, Ensembl release 110) and the SARS-CoV-2 England 02/2020 sequence (EPI_ISL_407073), using the Ensembl release 110 annotation. Crosslink data were plotted using a modified version of clipplotr (76). Data were either smoothed across a sliding window and shown as the rolling mean with a 95% confidence interval, or shown as bars with the mean and standard deviation per-nucleotide position, normalised to total library or viral library sizes, as indicated.

Peak-calling was performed using two approaches. For the host transcriptome, iCount-Mini (v4.0.1 https://github.com/ulelab/icount-mini) was used with default parameters and 100 permutations. Peaks were called for each replicate, and consensus peaks were called on significant crosslink positions, present in at least two replicates, merging adjacent shared positions within 20 bp, and scoring each consensus interval as the mean CPM-normalised crosslink score across replicates.

For viral genomes, peaks were identified using clippy (https://github.com/ulelab/clippy) (77) on the pooled replicates using a 50 nt window and minimum prominence and height factors of 3x mean. To group these peaks into HuR binding regions (HBRs) we used a gap-clustering approach. In brief, we calculated the gaps between the midpoint of neighbouring peaks. We then derived a genome-wide null model by shuffing peaks 2000 times within abundance segments defined by sgRNA structure (ORF1ab, and structural and accessory ORFs) and preserving the minimum 50 nt distance set by the clippy window parameter. We then compared the cumulative distributions of the observed gaps and the shuffled gaps to calculate a gap threshold where the difference was greatest. For HCoV-OC43 this gave a threshold of 807 nt; the same value was used for SARS-CoV-2 to ensure comparability. Neighbouring sites with midpoints less than the threshold were merged to derive candidate regions. For each candidate region we then required the ratio of mean crosslinks per nucleotide to mean crosslinks per nucleotide across the genome to be greater than 1 in every replicate. This defined our final set of HuR binding regions.

To classify HuR binding per host transcript, iCount peaks were intersected with the GENCODE v43 annotation, and assigned to genomic features (3′UTR, intron, 5′UTR, CDS). Transcripts were classified per replicate based on the distribution of crosslink scores across features: a transcript was classified as “intron-only” or “3′UTR-only” if ≥95% of its total crosslink score fell within the corresponding region(s); transcripts with binding in both the intron and 3’-UTR were classified as “both”, and transcripts with binding in the 5’-UTR or CDS, or binding in many regions, were classified as “other”. Differences were assessed by one-way ANOVA with Tukey post-hoc correction.

Enriched RNA-binding motifs were identified using PEKA (77). For each condition, crosslinks were summed across replicates and classified according to whether they sat within or outside of iCount consensus peaks. PEKA was run on 5-mers using default parameters, and occurrences were counted in a 20-nt window around each crosslink, compared to local background windows of 150 nt. Sequence logos were built from PEKA’s top 5 k-mer clusters for each condition using Logomaker. For scatter plots, per-replicate PEKA scores were normalised to account for differences in library size (z = (score – mean)/SD).

### Differential expression and differential binding analysis

For differential expression analysis of RNA-seq input samples, gene counts and lengths were obtained from nf-core/rnaseq (described above) and DESeq2 (78) was implemented in R (v4.4.0), with a design of ~ batch + condition, to account for technical differences between two independent experiments. Two input libraries (Mock_2 and RNA_2) with the lowest complexity (>97% PCR duplicates) were omitted. Genes with fewer than 10 counts in at least 2 samples were excluded. Median-of-ratios size factors were used for normalisation. Log-fold change shrinkage was applied using the adaptive shrinkage estimator (ashr).

For differential binding analysis, crosslink positions from each sample were assigned to genes by strand-specific overlap with GENCODE v43 gene spans, using custom Python scripts. Crosslinks overlapping more than one gene were weighted in proportion to their relative abundance (Salmon count divided by effective length) in the matched input RNA-seq library, so that each crosslink contributed one count in total. For region-level analysis, 3′-UTRs were defined for each gene as the union of annotated UTR segments downstream of the coding sequence, across all of its transcripts. Introns were defined as positions within the gene that were not exonic in any annotated transcript on the same strand. Following region filtering, any overlapping genes were weighted according to input RNA-seq, as above.

Differential binding was tested in DESeq2 with a design of ~ batch + condition. Total gene-assigned crosslink counts were used as size factors for both gene-level and region-level analyses, so that region-level changes are expressed relative to total HuR binding to genes. Genes with fewer than 10 normalised crosslinks in at least 4 samples were excluded. Dispersion was estimated using a local fit. Log-fold change shrinkage was applied using the adaptive shrinkage estimator (ashr) and p-values were weighted using independent hypothesis weighting (IHW). Size-factor-normalised counts were exported for visualisation using pheatmap (v1.0.13).

To assess whether changes in HuR binding exceeded changes in transcript abundance, crosslink counts and matched input RNA-seq counts were analysed in DESeq2 using a paired design (~ condition + condition:pair + condition:assay). Change in log_2_(CLIP/input) between conditions was tested as the difference between the condition-specific assay terms. CLIP counts were normalised by total crosslinks assigned to genes, and input counts by median-of-ratios size factors with Salmon effective lengths, as above, supplied as a combined normalisation matrix.

Gene set enrichment analysis was performed as described previously (46), using clusterProfiler (gseGO, v4.14.6) against Gene Ontology Biological Process (GO:BP) terms in R (v4.4.2). Genes were ranked by shrinkage-estimated log-fold change (ashr), with ties broken by p-value. Gene sets were restricted to between 10 and 500 genes, and significance was assessed at an adjusted p-value threshold of 0.05 (Benjamini-Hochberg). Redundant GO terms were removed using ‘simplify’ (Wang semantic similarity, cutoff = 0.6).

## Notes

### Competing Interest Statement

The authors have declared no competing interest.

