## Supplementary Figures for "HuR negatively regulates RIG-I expression and promotes coronavirus replication"

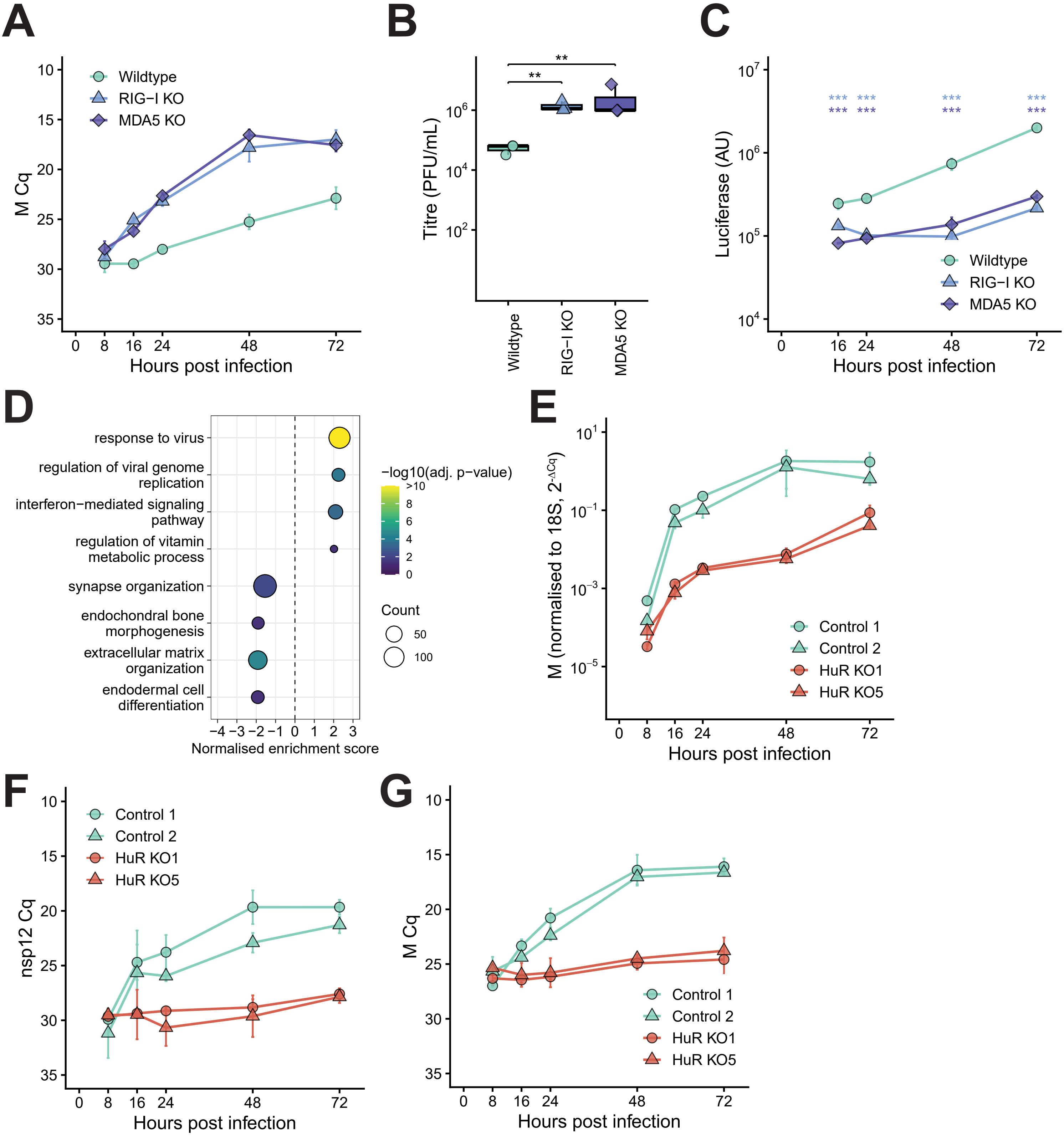


**Figure S1. HCoV-OC43 infection of RIG-like receptor KO and HuR KO A549-ACE2-TMPRSS2 cells.** (**A**) RT-qPCR analysis of viral RNA from parental wildtype, RIG-I KO, and MDA5 KO cell supernatants, following infection at MOI 3 up to 72 hours post infection, showing M gene. Data represent means and standard deviations of three biological replicates. (**B**) Infectious virus release from wildtype, RIG-I KO and MDA5 KO cells at 72 hours post infection at MOI 3, in plaque-forming units (PFU)/mL. Data represent three biological replicates, compared by one-way ANOVA with Tukey’s correction for multiple comparisons. **, $p < 0.01$. (**C**) Luciferase assay measuring IRF promotor activation in wildtype, RIG-I KO and MDA5 KO cells, following infection at MOI 3. (**D**) Gene set enrichment analysis of differentially expressed transcripts in HCoV-OC43-infected cells, by biological process. (**E-G**) RT-qPCR analysis of viral RNA from Control and HuR KO cell lysates (E) or supernatants (F-G), following infection at MOI 3, showing nsp12 (F) or M gene (E,G). Data represent means and standard deviations of three biological replicates of two independent cell clones.

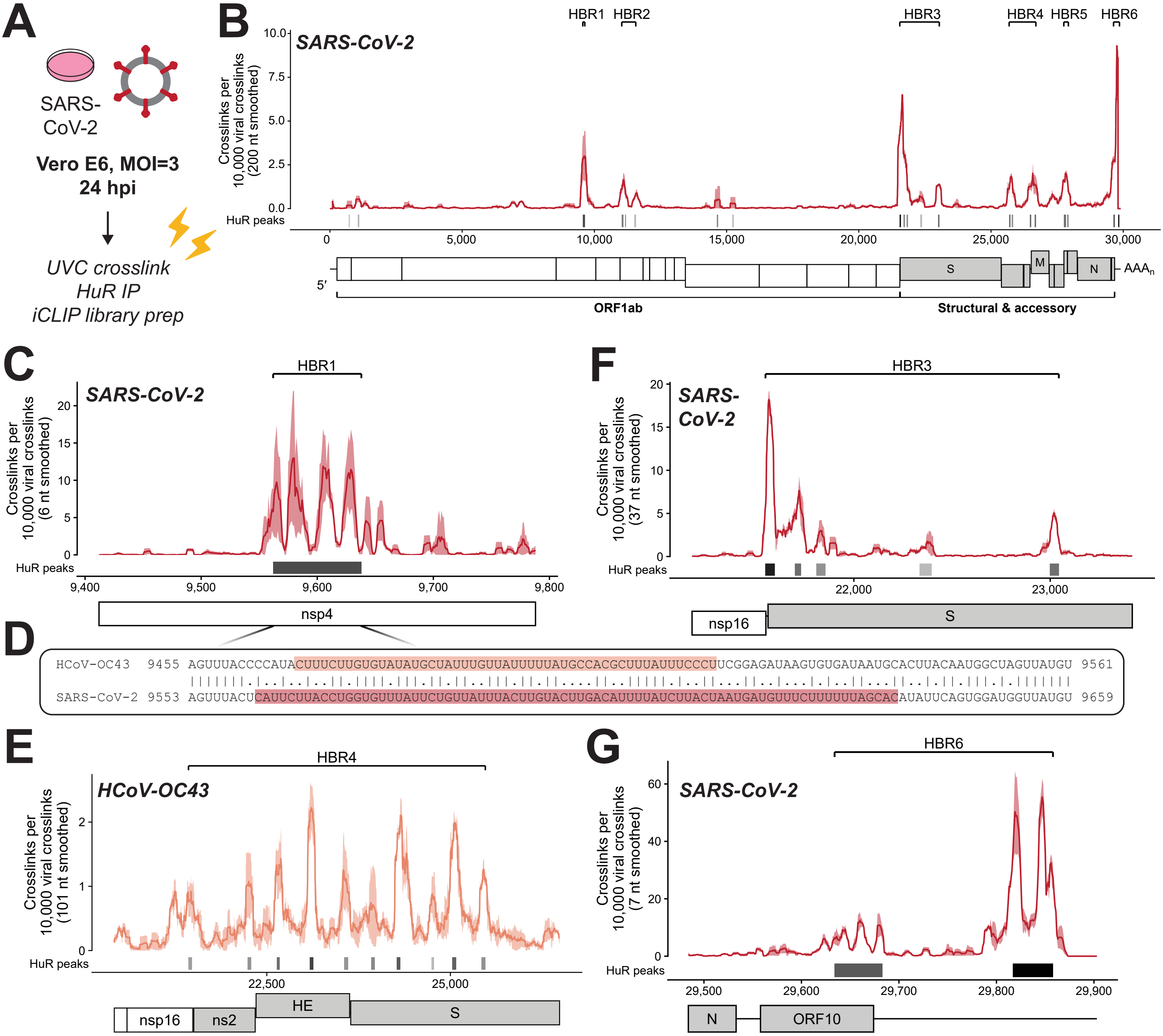



**Figure S2. HuR binding sites within HCoV-OC43 and SARS-CoV-2 coding regions.** (**A**) Experimental design for SARS-CoV-2 HuR iiCLIP. (**B**) Profile of HuR crosslinking to the SARS-CoV-2 genome. Crosslink signal is normalised to library size, smoothed across a 200 nt sliding window, and shown as the mean and 95% confidence interval of three biological replicates. (**C**) Zoom of the major HuR-binding region (HBR) in the nsp4 coding region of SARS-CoV-2. (**D**) Sequence alignment of SARS-CoV-2 and HCoV-OC43, showing a conserved HuR-binding region within nsp4. HuR binding peaks are highlighted. (**E,F**) Zoom of the HBR in the Spike coding region of HCoV-OC43 (E) or SARS-CoV-2 (F). (**G**) Zoom of the HBR in the 3′-UTR of SARS-CoV-2.

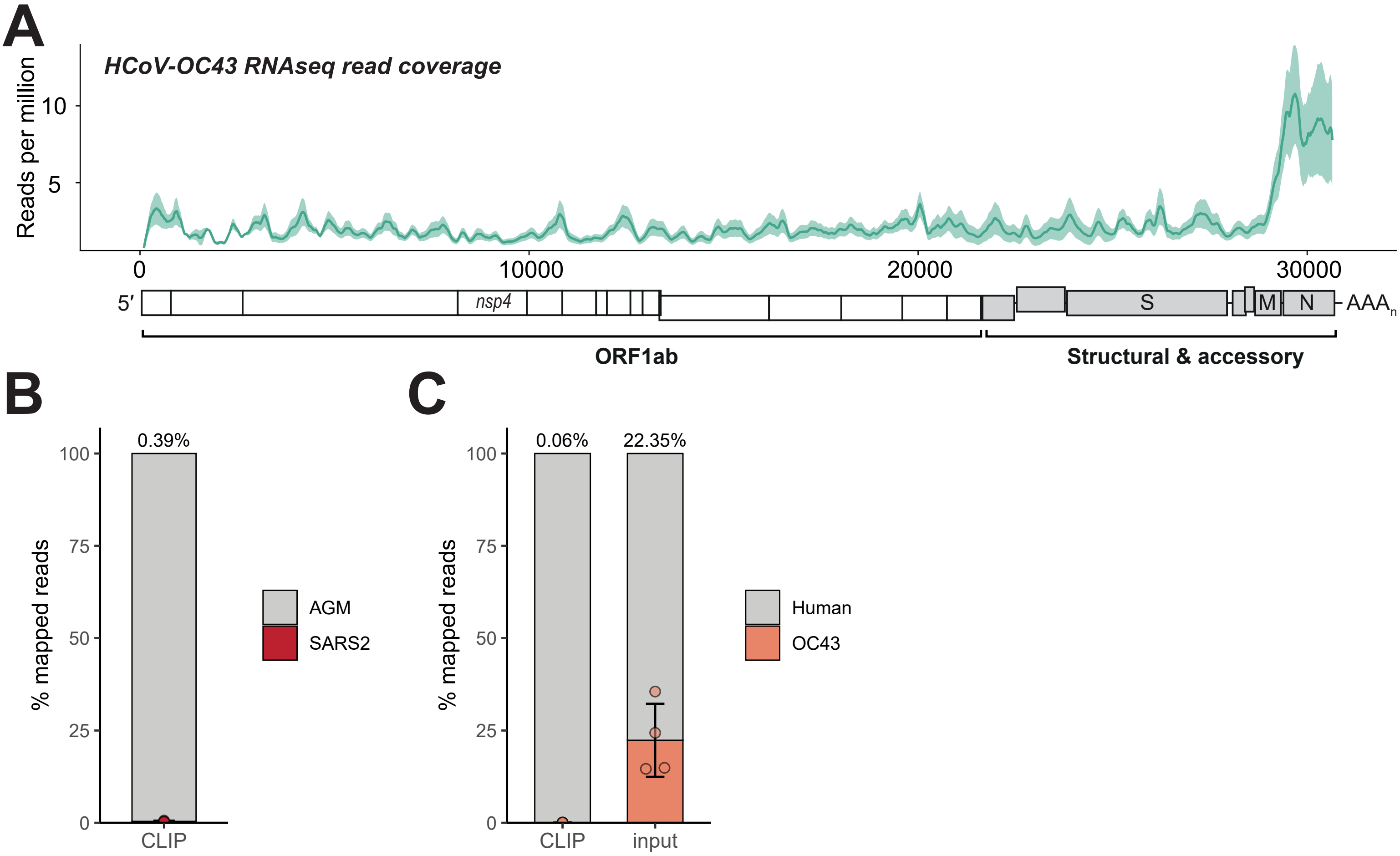


**Figure S3. Comparison of HCoV-OC43 iiCLIP and input RNA-seq.** (**A**) Read coverage across the HCoV-OC43 genome from AAT cells infected with HCoV-OC43, 24 hours post infection at MOI 3. (**B**) Percentage of reads mapped to SARS-CoV-2 in HuR-iiCLIP libraries (n = 3, AGM = African Green Monkey). (**C**) Percentage of reads mapped to HCoV-OC43 in HuR-iiCLIP and input RNA-seq libraries (n = 4).

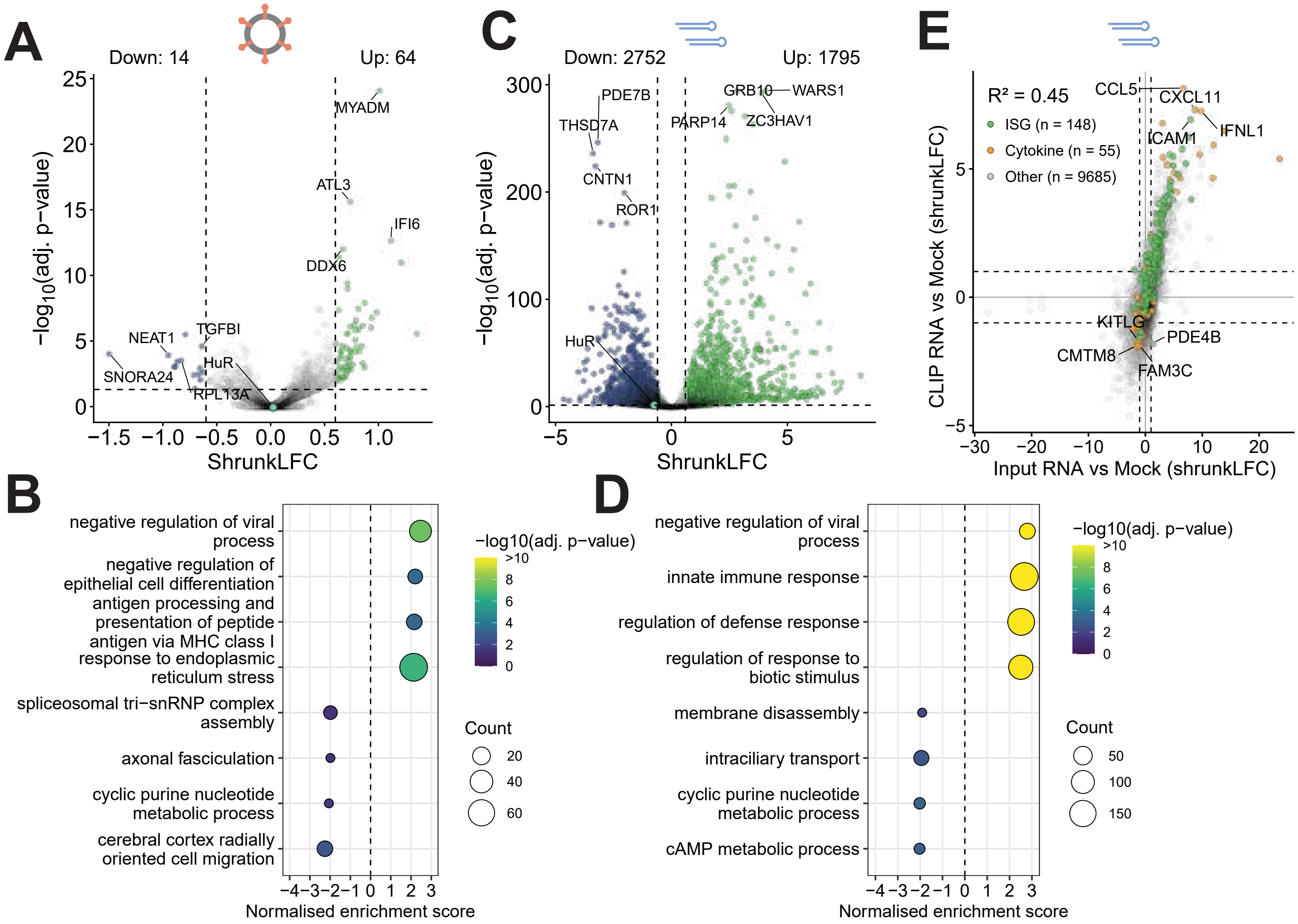


**Figure S4. Differential HuR crosslinking in HCoV-OC43 infection and RNA stimulation.** (**A,C**) Volcano plots showing differential HuR iiCLIP crosslinks at the gene level from AAT cells 24 hours following infection with HCoV-OC43 (A) or transfection with RIG-I agonist 3p-hpRNA (C), compared to mock cell controls, shown as shrunk $log_2$ fold change (LFC). Data represent at least four biological replicates across two independent experiments per condition. (**B,D**) Corresponding gene set enrichment analysis of differentially bound genes in HCoV-OC43-infected (B) and 3p-hpRNA-stimulated cells (D), by biological process. (**E**) Scatter plot showing differential HuR binding following 3p-hpRNA stimulation, show as shrunk $log_2$ fold change (LFC) in iiCLIP crosslink counts as a function of differential transcript abundance in input RNA-seq (shown in Figure 1C).

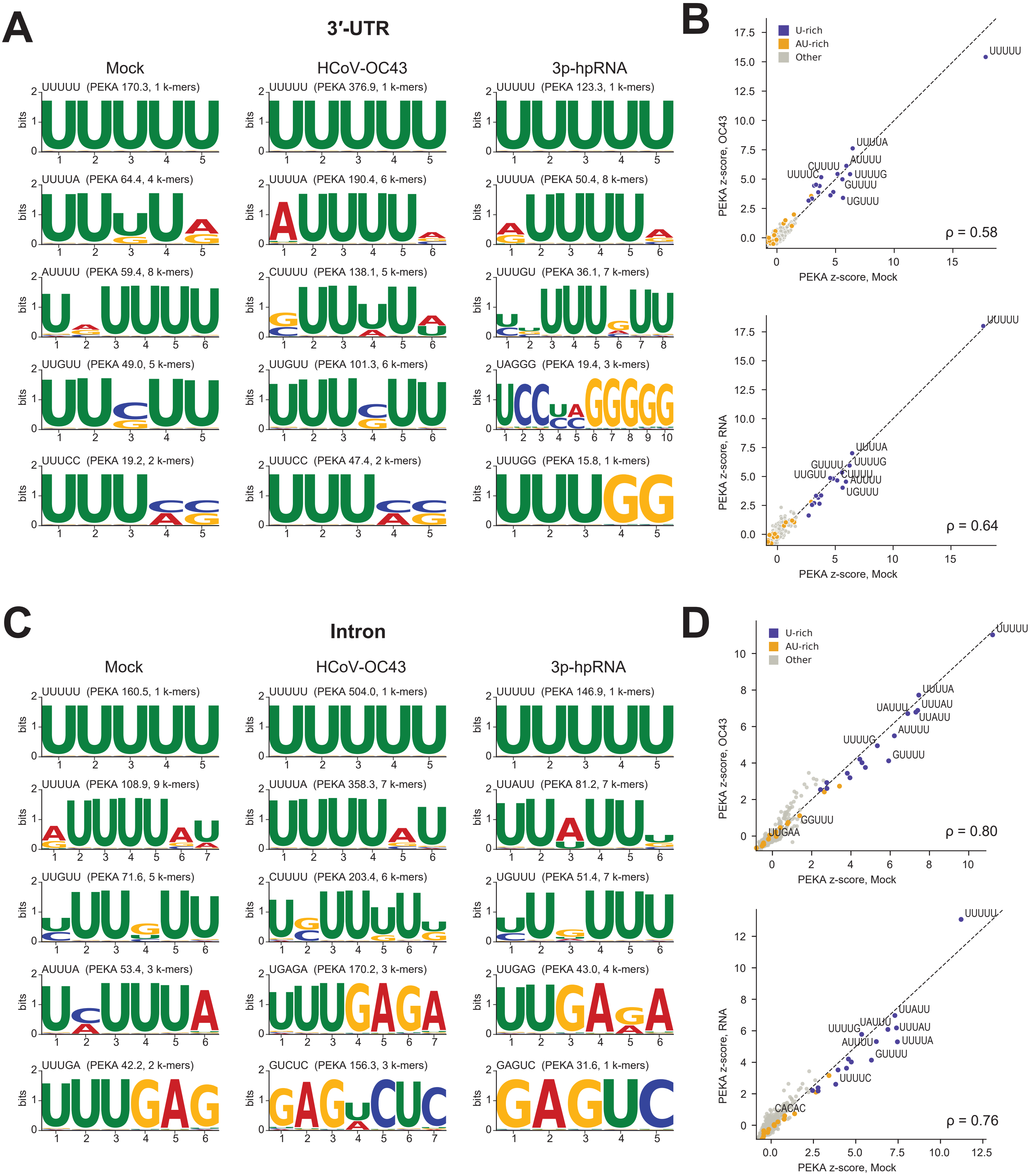



**Figure S5. HuR binding site analysis.** (**A,C**) Sequence logos, showing significantly enriched k-mers in HuR peaks from 3′-UTRs (A) or introns (C), called by PEKA. (**B,D**) Scatter plots of enriched k-mers in HuR peaks from 3′-UTRs (B) or introns (D), comparing frequency in Mock cells to HCoV-OC43 infection (upper) or 3p-hpRNA-stimulation (lower), ranked by normalised PEKA score (see Methods).

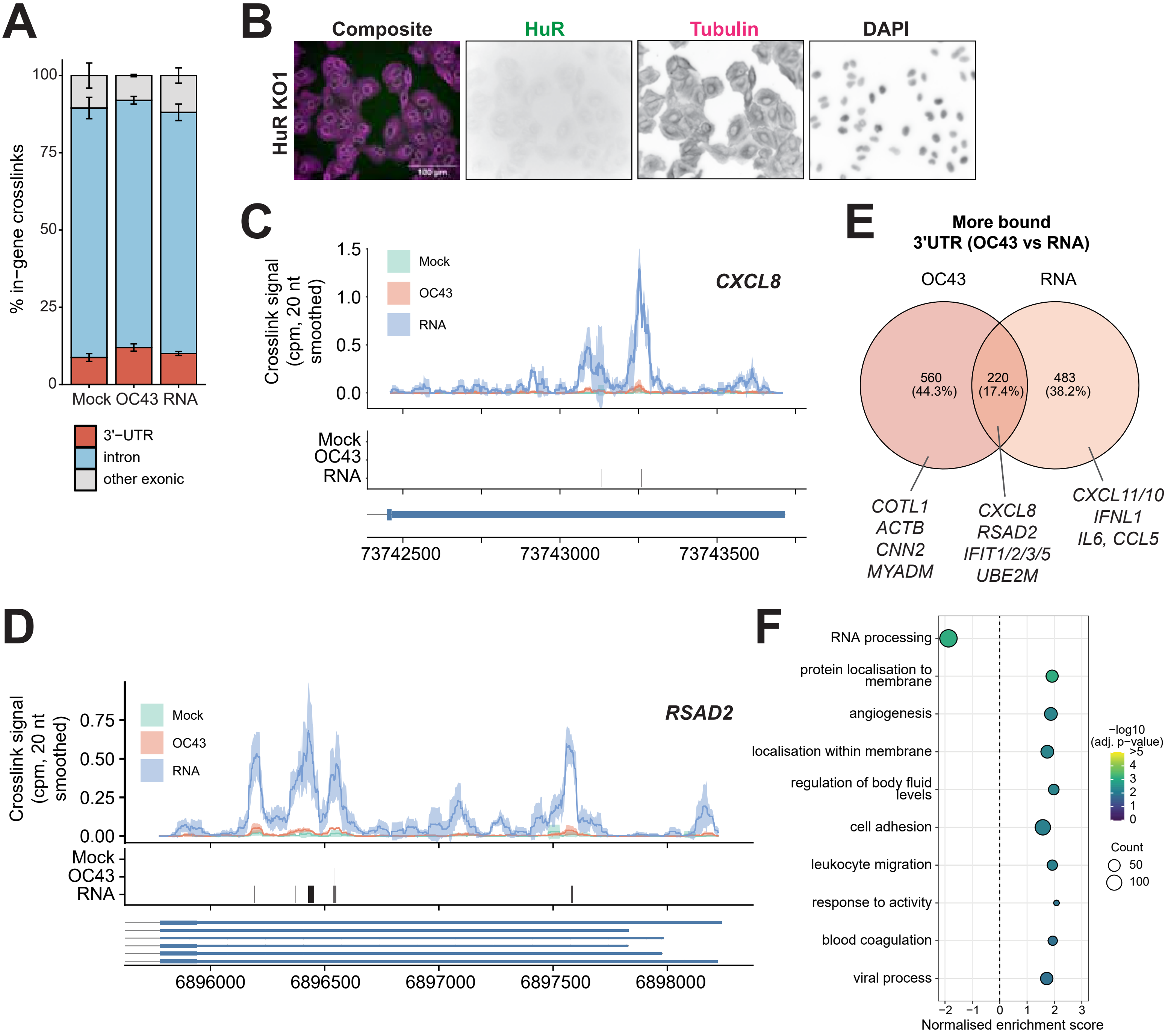


**Figure S6. Differential HuR 3’-UTR binding during HCoV-OC43 infection and 3p-hpRNA treatment.** (**A**) Regional assignment of HuR crosslinks to 3′-UTRs, introns or other gene regions, as a proportion of total crosslinks. (**B**) Immunofluorescence microscopy of HuR KO cells. Composite images show HuR (green) overlaid with Tubulin (magenta). Nuclei are indicated by dashed outlines. (**C,D**) HuR crosslinking to the *CXCL8* (C) or *RSAD2* (D) 3′-UTRs. Crosslink signal was normalised to library size and smoothed across a 20 nt window, and shown as the mean and 95% confidence interval of at least four biological replicates. Significant crosslink peaks were called using iCount. Peaks present in at least two replicates were merged across 20 nt windows, and are coloured by normalised crosslink score. (**E**) Venn diagram of HuR 3′-UTR targets with increased binding (shrunkLFC $> 0.6$, adjusted $p < 0.05$), following HCoV-OC43 infection or 3p-hpRNA stimulation compared to mock cells. (**F**) Gene set enrichment analysis of differentially bound 3′-UTRs in 3p-hpRNA-stimulated cells, after correction for input RNA abundance, by biological process.

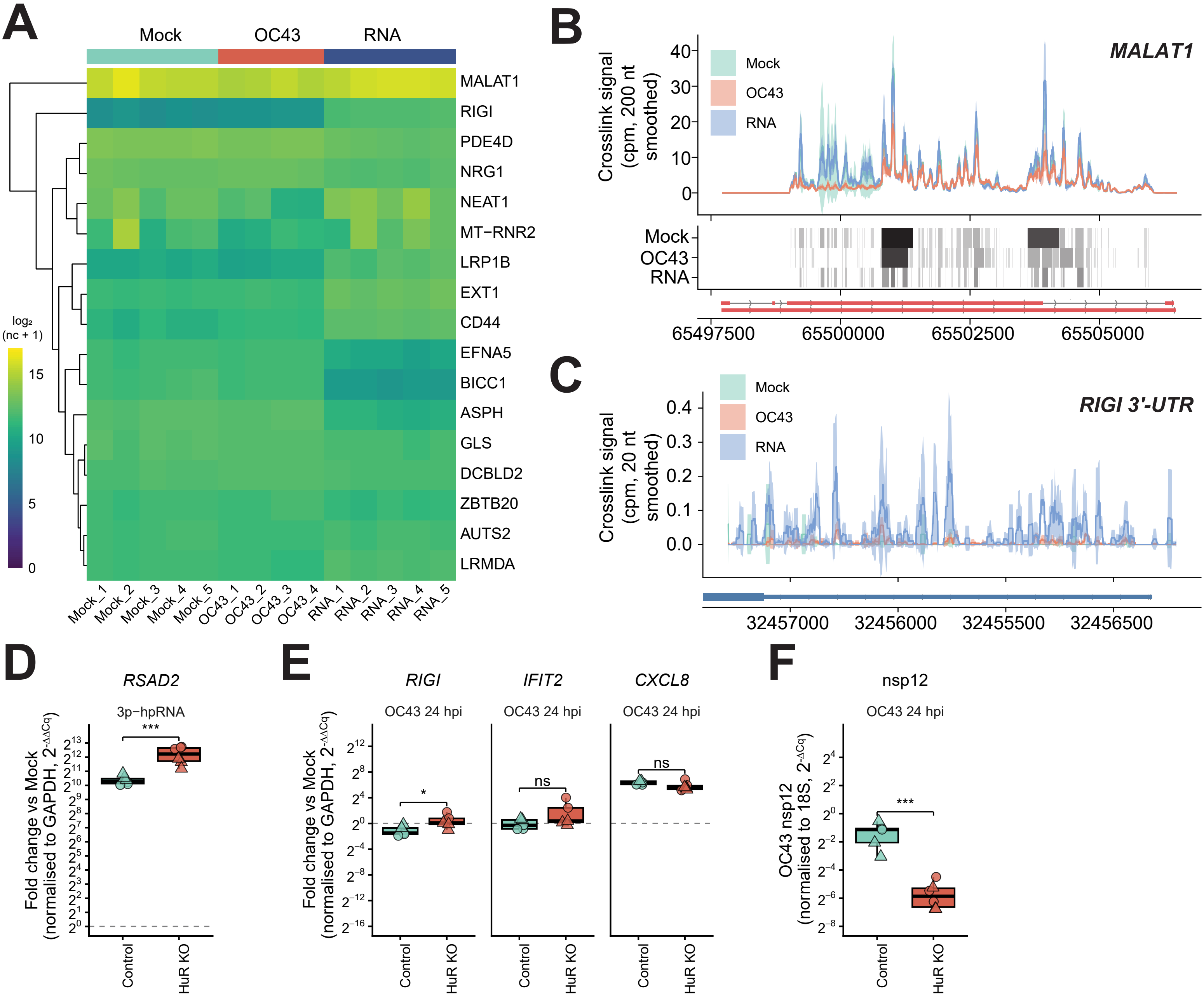


**Figure S7. Transcript-wide HuR binding during HCoV-OC43 infection and 3p-hpRNA treatment.** (**A**) Heatmap showing the top 10 HuR-bound transcripts in mock, HCoV-OC43-infected (OC43) or 3p-hpRNA-transfected (RNA) cells, coloured by $\log_2$ normalised counts (nc), per replicate. (**B-C**) HuR crosslinking to the *MALAT1* transcript (B) or *RIGI* 3′-UTR (C). Crosslink signal was normalised to library size and smoothed across a 200 nt (B) or 20 nt (C) window, and shown as the mean and 95% confidence interval of at least four biological replicates. Significant crosslink peaks were called using iCount. Peaks present in at least two replicates were merged across 20 nt windows, and are coloured by normalised crosslink score. For *MALAT1*, the two longest transcript isoforms are shown. (**D-E**) RT-qPCR analysis of Control and HuR KO cells, showing *RSAD2* mRNA expression following 3p-hpRNA transfection (D) or *RIGI*, *IFIT2* or *CXCL8* mRNA expression following HCoV-OC43 infection, normalised to GAPDH and expressed as fold change over mock ($2^{-\Delta\Delta Cq}$). (**F**) RT-qPCR analysis of viral RNA (nsp12) normalised to 18S ($2^{-\Delta Cq}$). Data are at least two biological replicates of two independent clones per condition. For each gene, expression in Control and KO cells was compared by pairwise t-tests on log-transformed values. *, $p < 0.05$; **, $p < 0.01$; ***, $p < 0.001$; ns, not significant.
